# Explainable and Confidence-Aware Reverse Vaccinology for Prioritizing a Multi-Epitope Vaccine Candidate against Multidrug-Resistant *Elizabethkingia miricola*

**DOI:** 10.64898/2026.12.13.773527

**Authors:** Dhruv Sharma, Parul Sharma

## Abstract

Antimicrobial resistance is a rising concern, and pathogens like *Elizabethkingia miricola* need attention. However, vaccine development against *E. miricola* remains limited, particularly with respect to systematic antigen prioritization and explainable machine-learning-assisted epitope selection. This study aimed to identify and prioritize potential vaccine candidates against *E. miricola* by combining reverse vaccinology, immunoinformatics and Machine Learning. The reference proteome, containing 4,023 proteins, was filtered and the filtering retained 22 high-priority candidate antigens. For the cytotoxic T-lymphocyte (CTL) epitope classification, XGBoost achieved an accuracy of 0.91, a receiver operating characteristic area under the curve (ROC-AUC) of 0.95, and a Brier score of 0.08. The helper T-lymphocyte (HTL) and B-cell model summaries had ROC-AUC values of 0.90 and 0.83, respectively. High confidence epitopes were screened in silico for allergenicity and toxicity, while the HTL candidate epitopes were screened for IFN-γ induction. The CTL and HTL epitopes were screened for population coverage and conservation. Structure-based modelling, docking, normal mode analysis, vaccine-only molecular dynamics, and immune simulations were the hypothesis-generating methods used to evaluate construct feasibility. The general findings from computation provide enough evidence to regard the construct as a candidate to be tested experimentally in future studies but do not establish recombinant expression, activation of receptors, immunogenicity, and protection. Limitations to this approach include using only one reference proteome, lack of independent validation of ML models, and unavailable raw structural data.

## Introduction

Antimicrobial resistance (AMR) is reducing the effectiveness of established therapies and increasing the clinical burden of infections that are difficult to treat. A global analysis of bacterial AMR in 2019 estimated 1.27 million deaths directly attributable to resistance and 4.95 million deaths associated with resistant bacterial infections (Murray et al., 2022). Vaccines can reduce AMR directly by preventing infections caused by resistant pathogens and indirectly by lowering antibiotic consumption and the pressure that promotes resistance (Micoli et al., 2021).

As it is known, prevention is better than cure. *Elizabethkingia miricola* is a non-fermenting, Gram-negative member of the family *Weeksellaceae* that has emerged as an opportunistic cause of hospital-associated infections, particularly among critically ill or immunocompromised patients. These can persist in hospital environments, are difficult to distinguish from other strains reliably (Lin et al., 2019). A recent ICU cluster showed their ability to persist (Soler-Iborte et al., 2024). These diagnostic, ecological, and therapeutic constraints support systematic antigen discovery as a preliminary step toward preventive intervention. No approved vaccine or established experimental vaccine-development pipeline for *E. miricola* was identified.

Reverse vaccinology starts antigen discovery from the organism’s genome or proteome, and not its culturing (Rappuoli, 2000; Sette & Rappuoli, 2010). Contemporary workflows drop redundant and host-homologous proteins, prioritize accessible and antigenic targets, and identify peptides capable of engaging cytotoxic T-lymphocyte, helper T-lymphocyte, and B-cell response pathways. Current methodological guidance emphasizes that computational screening should produce a biologically defensible shortlist for experimental validation, and is not to be interpreted as evidence of immunogenicity or protection (Goodswen et al., 2023). This methodology is appropriate for *E. miricola* because there is a lack of a vaccine pipeline and comprehensive experimentally validated epitope datasets. Conventional epitope-ranking pipelines commonly depend on fixed binding, antigenicity, allergenicity, toxicity thresholds. Machine learning can integrate multiple physicochemical and sequence-derived features, while ESM-2 (Evolutionary Scale Modelling) provides contextual representations learned from large protein-sequence collections (Rives et al., 2021; Lin et al., 2023). SHAP (SHapley Additive exPlanations) attribution can identify features that influence model outputs (Lundberg & Lee, 2017), and confidence-aware tiers can distinguish robustly prioritized candidates from borderline predictions without equating confidence with biological validity (Abdar et al., 2021). Accordingly, the present study evaluated 4,023-proteins in *E. miricola* proteome through sequential filtering, CTL (Cytotoxic T Lymphocytes), HTL (Helper T Lymphocytes), and B-cell epitope prediction, comparative machine-learning assessment, SHAP-based interpretation, confidence-tier prioritization, and downstream biological and construct-level evaluation (evaluation of the full 272-amino-acid vaccine construct). The objective was to improve the transparency and traceability of candidate selection while retaining the explicitly computational scope.

Reverse vaccinology shifted vaccine-antigen discovery toward systematic interrogation of pathogen genomes and proteomes (Rappuoli, 2000). Subsequent integration with systems immunology, structural biology, and epitope engineering expanded the approach beyond protein shortlisting to the rational design of multi-epitope constructs (Sette & Rappuoli, 2010; Rappuoli et al., 2016). Recent assessments of reverse-vaccinology practice show that current workflows are increasingly modular, but their outputs remain informed predictions that require experimental confirmation (Goodswen et al., 2023). For multi-epitope vaccine design, the methodological priority is therefore not the accumulation of numerous threshold-positive peptides, but the construction of a traceable shortlist supported by complementary biological and computational evidence.

Immunoinformatics provides peptide-level refinement through prediction of antigen presentation and antibody-accessible sequence regions. NetMHCpan and NetMHCIIpan estimate peptide presentation by major histocompatibility complex class I and class II molecules, respectively (Jurtz et al., 2017; Reynisson et al., 2020), whereas BepiPred-2.0 predicts linear B-cell epitope regions using a model trained with structural epitope information (Jespersen et al., 2017). Post-prediction assessment can remove candidates with predicted allergenic or toxic properties (Sharma et al., 2021, 2022), while HLA population-coverage and conservancy analyses can estimate the theoretical breadth and sequence retention of a prioritized epitope set (Fleri et al., 2017; Dhanda et al., 2013). Such analyses are derived from screening tools and should not be interpreted as demonstrations of clinical safety or population-level protection.

Machine-learning models can capture nonlinear associations among peptide descriptors that are not represented by single cut-off values. Logistic regression provides an interpretable baseline, whereas random forests and XGBoost can model higher-order interactions among features. Model evaluation should extend beyond accuracy to precision, recall, F1 score, Matthews correlation coefficient, and ROC-AUC, together with probability-focused measures such as the Brier score and calibration curves (Chicco & Jurman, 2020). A model may rank candidates effectively while assigning overconfident probabilities; uncertainty quantification and calibration are therefore important when model outputs determine which peptides advance to resource-intensive downstream screening (Abdar et al., 2021).

Protein language models learn contextual representations from large sequence collections and can augment manually specified physicochemical descriptors. ESM-2-derived representations encode sequence context associated with protein structure and function (Rives et al., 2021; Lin et al., 2023), which is potentially valuable when experimentally characterized examples are limited. However, the biological meaning of individual high-dimensional embedding features is not self-evident. Principal component analysis can provide an exploratory visualization of the representation space, but clustering in a reduced projection does not constitute independent evidence of biological class separation. SHAP attribution can improve model transparency by identifying influential input features (Lundberg & Lee, 2017), although feature attribution describes model behavior and does not establish biological causality. Reproducible use of protein language models also requires reporting the model variant, embedding layer, pooling procedure, and feature-integration strategy.

Construct-level analyses provide additional, but still computational, evidence after epitope prioritization. AlphaFold and ColabFold generate residue-wise confidence profiles that help distinguish relatively well-defined regions from flexible linker-rich segments (Jumper et al., 2021; Mirdita et al., 2022). ClusPro docking proposes receptor-interaction poses, while normal mode analysis and molecular dynamics examine collective motions and conformational behavior within the assumptions of the selected structural model (Kozakov et al., 2017; López-Blanco et al., 2014). Immune simulation similarly provides hypothesis-generating trajectories for antigen clearance, lymphocyte responses, cytokines, and memory. The study therefore explores the integration of ESM-2 representations, comparative model evaluation, SHAP explainability, calibrated confidence-based prioritization, and downstream construct assessment within a single reverse-vaccinology workflow. The pipeline intends to strengthen candidate-selection transparency, not to substitute for laboratory validation.

## Methods

The study was in silico that combined proteome filtering, epitope prediction and presentation support, feature engineering, machine-learning prioritization, post-prioritization biological screening, construct assembly, structural assessment, and immune simulation. Sequence identifiers and intermediate outputs were logged to preserve traceability across analytical stages. The computational environment used for this study comprised Python 3.10, Biopython 1.81, pandas 2.0, NumPy 1.24, scikit-learn 1.3, XGBoost 2.0, SHAP 0.44, and matplotlib 3.7. The complete analytical workflow is summarized in Figure 1.

**Figure 1:**
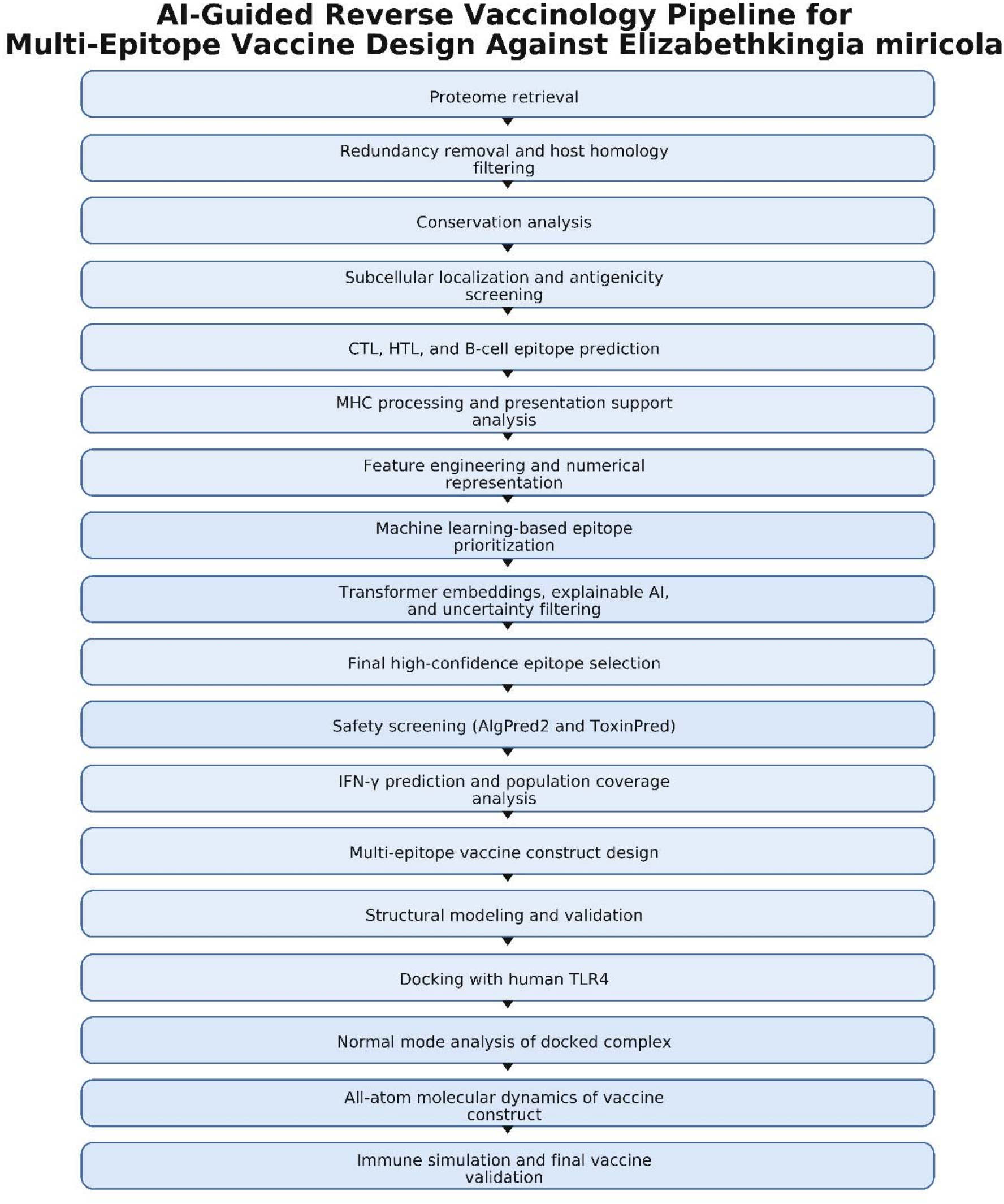
Schematic representation of the AI-guided reverse-vaccinology workflow used for epitope prediction, confidence-aware prioritization, and multi-epitope vaccine design against *Elizabethkingia miricola*.

### Proteome Retrieval and Preprocessing

The complete NCBI RefSeq reference proteome for *Elizabethkingia miricola* was retrieved in FASTA format and had 4,023 proteins. Near-identical sequences were clustered at 90% sequence identity using CD-HIT v4.8.1 with the default protein word size, and one representative sequence was retained from each cluster. The resulting non-redundant proteins were compared with the human reference proteome using BLASTp v2.14+. Proteins were excluded as putative host homologs when the reported alignment met both an E-value threshold of ≤ 1 × 10 and a sequence-identity threshold of ≥ 35%. The remaining non-redundant, pathogen-specific proteins were retained for subsequent localization and antigenicity screening.

### Subcellular Localization and Antigenicity

SignalP 6.0 was run with the Gram-negative bacterial setting to identify secretion-associated signal-peptide classes, including Sec/SPI, Sec/SPII, and Tat/SPI. TMHMM 2.0 was used to predict transmembrane topology. Proteins with extensive multi-pass topology were deprioritized because of anticipated accessibility and expression constraints; proteins with limited transmembrane topology or potentially exposed regions remained eligible for subsequent screening. VaxiJen v2.0 was applied with the bacterial model, and a score of ≥ 0.40 was used as an inclusive early-stage antigenicity threshold. This score was treated as a filtering criterion rather than evidence of immunogenicity.

### Epitope Prediction

CTL candidates of 8-11 amino acids were predicted with NetMHCpan 4.1 using the HLA class I panel noted in the prediction outputs. Peptides with %Rank ≤ 0.5 were designated strong binders, and those with %Rank > 0.5 to ≤ 2.0 were retained as weaker binders (Reynisson et al., 2020). HTL candidates were predicted as 15-mers with NetMHCIIpan 4.0; %Rank ≤ 2.0 denoted strong binders, and %Rank > 2.0 to ≤ 10.0 denoted weaker binders (Reynisson et al., 2020). Linear B-cell regions were predicted using BepiPred-2.0 using the default threshold and were consolidated into contiguous peptide segments (Jespersen et al., 2017). Where available, CTL candidates were annotated with proteasomal-cleavage and TAP-transport support, and HTL candidates retained HLA-DR, HLA-DP, and HLA-DQ presentation information.

### Datasets

CTL, HTL, and B-cell datasets were prepared independently. Each dataset contained the peptide sequence, parent protein, residue position, epitope class, and processing or presentation evidence. The same random seed was used across splitting procedures. Physicochemical variables included peptide length, molecular weight, amino-acid composition, GRAVY, theoretical isoelectric point, aromaticity, aliphatic index, instability index, and net charge. Missing-value imputation and numerical standardization were fitted on the training data and then applied to validation and test data to limit data leakage. 70% of the dataset was used for training, 15% for validation, and 15% for testing.

### ESM-2 Representation and PCA

Peptide sequences were encoded with ESM-2 protein language model and concatenated with standardized physicochemical descriptors to form hybrid feature matrices (Rives et al., 2021; Lin et al., 2023). Principal component analysis (PCA) was used only for exploratory dimensionality reduction and visualization of the representation space. PCA projections were not treated as independent evidence of biological class separation or model validity.

### Machine-Learning Models and Model Selection

Logistic regression, random forest, regularized RF, and XGBoost classifiers were trained separately for the CTL, HTL, and B-cell datasets. Logistic regression used L2 regularization, the L-BFGS solver, a maximum of 1,000 iterations, and class weighting. Random forest used 300 trees, bootstrap sampling, balanced class weights, and square-root feature sampling at each split. XGBoost used a binary logistic objective, 300 estimators, a learning rate of 0.05, a maximum depth within the range of 3-5, subsample = 0.80, colsample_bytree = 0.80, and L1/L2 regularization. Exact class-weight values, the maximum-depth choice for each epitope class, regularization coefficients, early-stopping settings, and the complete search space were not reported. The validation dataset was used to select the optimal model parameters, while the separate test dataset was used to evaluate the model’s final performance.

### Evaluation & Explainability

Performance on the held-out test set was summarized using accuracy, precision, recall, F1 score, Matthews correlation coefficient, ROC-AUC, and Brier score (Chicco & Jurman, 2020). SHapley Additive exPlanations (SHAP) were applied to the selected XGBoost model to examine global and local contributions from physicochemical descriptors and ESM-2-derived variables (Lundberg & Lee, 2017).

### Confidence-Aware Tiers

Confidence tiers were assigned after class-specific probability estimation. High-confidence candidates were operationally defined by a mean predicted probability ≥ 0.80 together with qualitative evidence of low uncertainty and stable ranking across repeated model runs. Grey-zone candidates had intermediate probabilities, generally 0.50-0.79, or unstable agreement, whereas low-confidence candidates had probabilities < 0.50 or high uncertainty. Only high-confidence candidates advanced to post-prioritization screening and construct assembly. The analysis is therefore described as operational confidence stratification, not formal Bayesian uncertainty quantification (Abdar et al., 2021).

### Allergenicity, Toxicity, IFN-γ, Population Coverage, and Conservancy

AlgPred 2.0 and the reported ToxinPred2 workflow were used to screen predicted allergenicity and toxicity, respectively; candidates flagged by either screen were excluded from final selection (Sharma et al., 2021, 2022). IFNepitope was applied to selected HTL peptides to assess predicted IFN-γ-inducing potential (Dhanda et al., 2013). HLA restrictions for final CTL and HTL candidates were submitted to the IEDB population-coverage tool (Fleri et al., 2017). Population coverage was interpreted as an allele-frequency-based theoretical estimate, not evidence of clinical protection. Conservancy was analyzed by aligning final CTL, HTL, and B-cell sequences to their parent proteins and available *E. miricola* or related Elizabethkingia records; sequences showing ≥ 90% identity were preferred, with exact or near-exact matches emphasized for short CTL peptides.

### Multi-Epitope Vaccine Construction

The construct has 272 residues (Figure 7). Linkers were used to separate functional blocks and reduce potential junctional artifacts; this design rationale does not establish natural processing or immunogenicity.

### Structural Modelling, Docking, NMA, Molecular Dynamics, and Immune Simulation

AlphaFold2 was accessed through ColabFold, and the highest-ranked construct model was retained for residue-wise pLDDT assessment (Jumper et al., 2021; Mirdita et al., 2022). Linker-rich, epitope-rich, and terminal regions were interpreted separately, and the model was treated as a structural hypothesis. The ColabFold model preset, version, database release, template setting, recycle count, random seed, relaxation protocol, and model-selection rule beyond the available rank were not reported. The construct was docked to human TLR4 with ClusPro 2.0; the ten reported clusters were compared by cluster size, cluster-center score, lowest-member score, orientation, and interface region (Kozakov et al., 2017). The selected vaccine–TLR4 pose was evaluated by iMODS normal-mode analysis for low-frequency collective motion, deformability, and eigenvalue behavior (López-Blanco et al., 2014); the server settings were not reported. All-atom explicit-solvent molecular dynamics was performed for the vaccine construct alone, not for the vaccine–TLR4 complex. The documented workflow identifies preparation through the Dynamics Automated Virtual Environment and records GROMACS only as “2022/2023”; the exact GROMACS release was not reported. RMSD, RMSF, intramolecular hydrogen bonds, radius of gyration, and solvent-accessible surface area were the documented analyses. C-ImmSim was used to generate hypothesis-generating antigen, antibody, T-cell, cytokine/IFN-γ, and memory-response trajectories; the simulation schedule and server parameters were not reported.

Google Colab is a cloud-hosted notebook environment that can provide computational resources as required. ColabFold is the structure-prediction workflow through which AlphaFold2 was accessed in the documented workflow. GROMACS is the separate molecular-dynamics engine identified for the vaccine-only simulation. No Google Colab notebook, runtime specification, ColabFold configuration, or exact GROMACS release was available; therefore, those details were not reconstructed. Docking and normal-mode analysis concerned the vaccine–TLR4 complex; the subsequent molecular-dynamics simulation concerned the isolated vaccine construct.

## Results

Results are presented in the order of the computational workflow, from proteome reduction and peptide-dataset preparation through machine-learning prioritization, post-prioritization biological screening, construct assembly, and construct-level structural and immune-simulation assessment. All findings are in silico outputs and are not experimental observations.

### Proteome Filtering and Dataset Characteristics

The NCBI RefSeq proteome had 4,023 sequences. CD-HIT clustering kept 3,928 unique proteins (97.6% of the starting proteome). Host-homology exclusion kept 3,784 (96.3% of the non-redundant set; 94.1% of the starting proteome) pathogen-specific proteins. Subcellular-localization screening narrowed the set down to 312 candidates. Antigenicity screening kept 89 proteins. Integrated prioritization gave 22 high-priority candidates (0.55% of the proteome).

The peptide datasets preserved the expected class-specific length patterns: CTL candidates were 8–11 amino acids, HTL candidates were 15 amino acids, and linear B-cell candidates covered a broader length range. Figure 2 visualizes the resulting class-specific peptide-length distribution. GRAVY values were distributed around the central range, and the combined peptide set contained acidic, near-neutral, and basic sequences.

**Figure 2:**
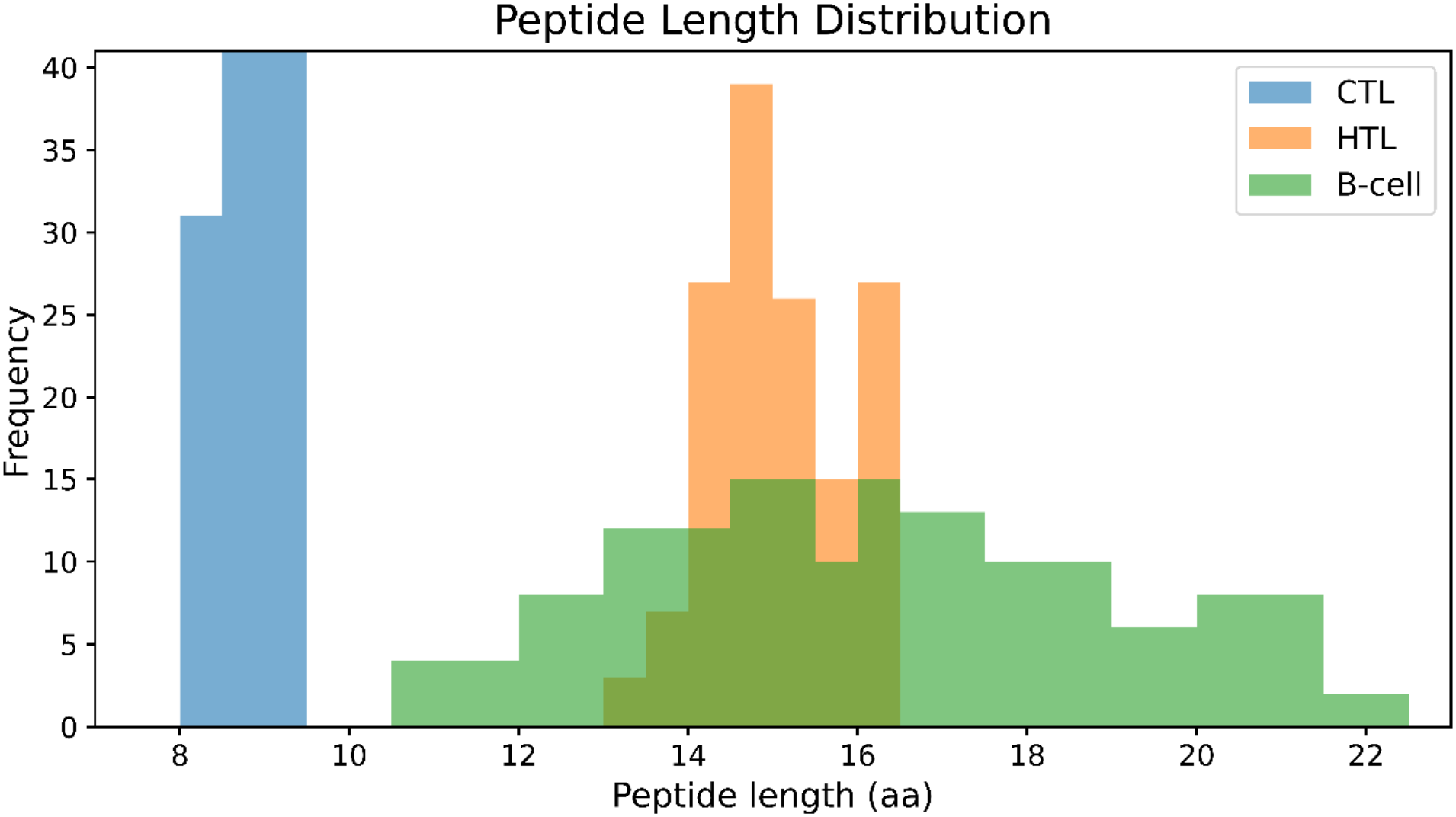
Peptide-length distribution for candidate datasets.

### Allergenicity, Toxicity, IFN-γ Support, Population Coverage, and Conservancy

Only high-confidence candidates underwent post-prioritization screening. The retained CTL, HTL, and B-cell peptides were predicted to be non-allergenic and non-toxic by AlgPred 2.0, ToxinPred2. Shortlisted HTL peptides showed predicted IFN-γ-inducing potential. The combined CTL and HTL set showed ∼92.5% global population coverage with regional variation.

**Table 1:**
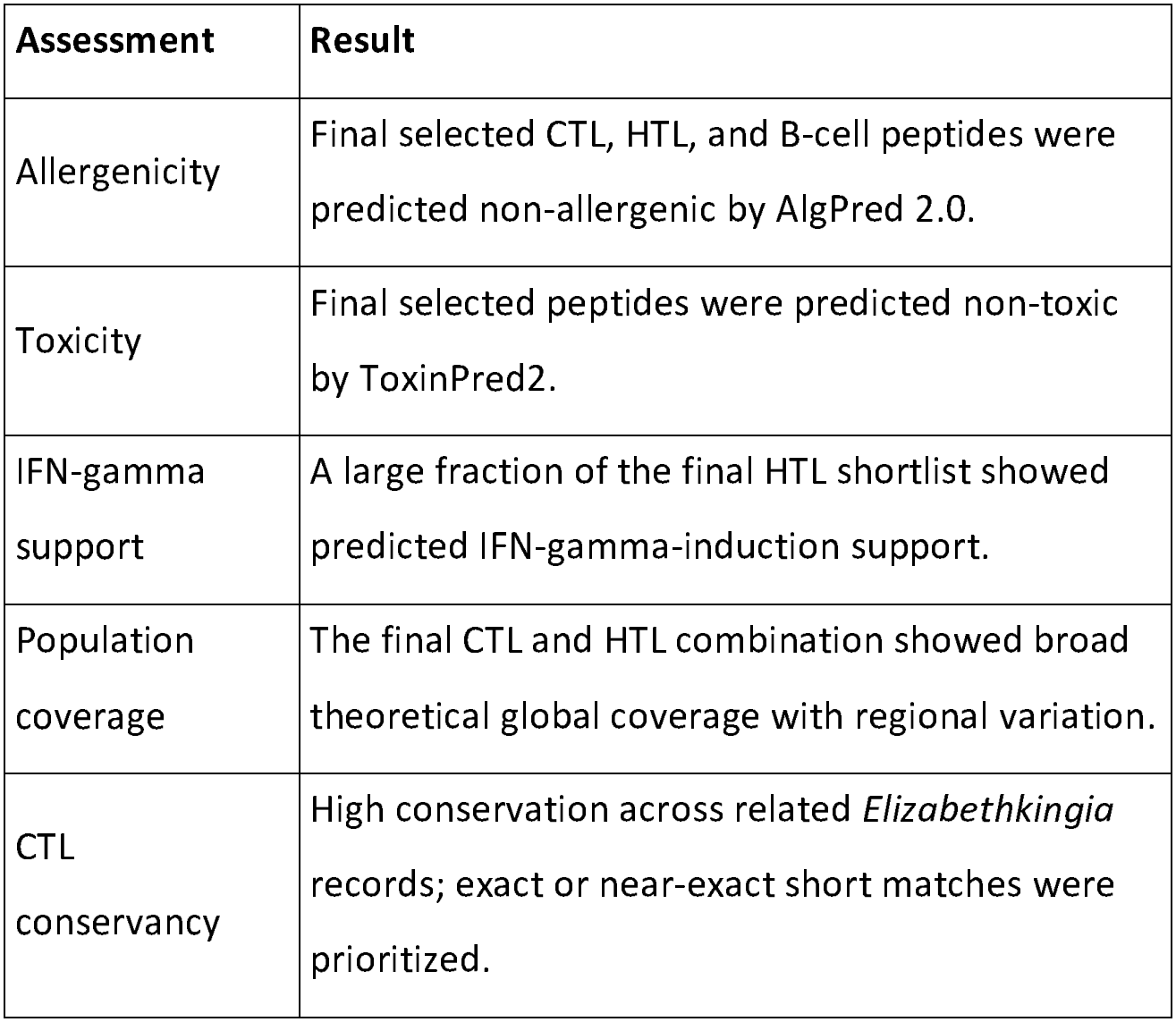
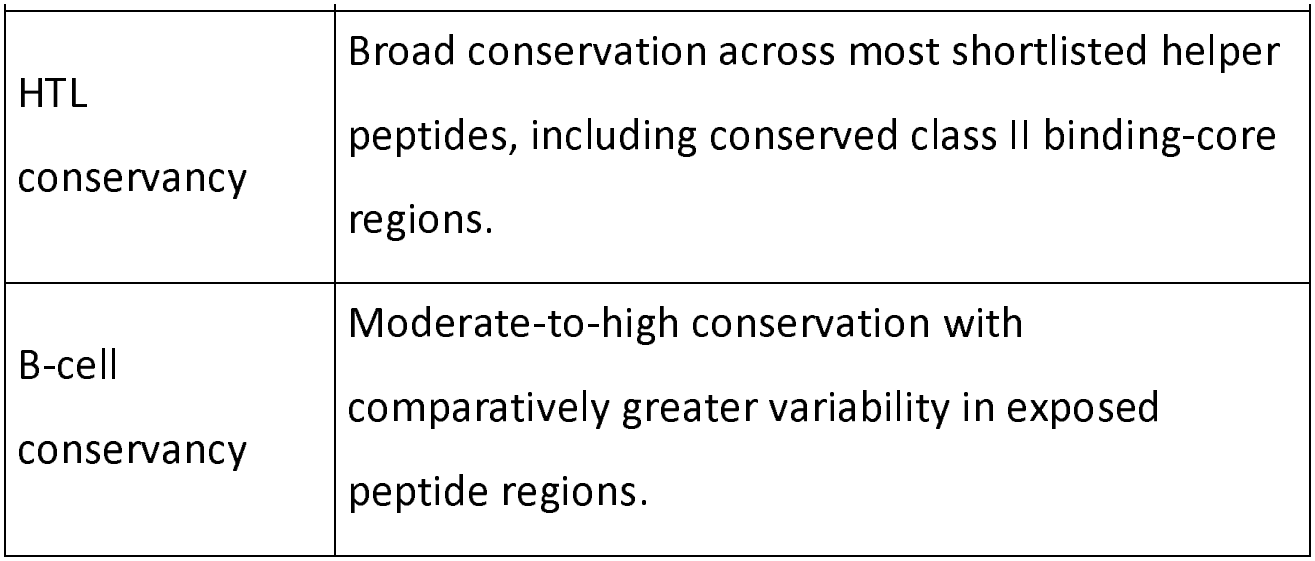
Computational screening and conservancy summary for the final ML-prioritized epitope set.

| **Assessment** | **Result** |
|---|---|
| Allergenicity | Final selected CTL, HTL, and B-cell peptides were predicted non-allergenic by AlgPred 2.0. |
| Toxicity | Final selected peptides were predicted non-toxic by ToxinPred2. |
| IFN-gamma support | A large fraction of the final HTL shortlist showed predicted IFN-gamma-induction support. |
| Population coverage | The final CTL and HTL combination showed broad theoretical global coverage with regional variation. |
| CTL conservancy | High conservation across related *Elizabethkingia* records; exact or near-exact short matches were prioritized. |
| HTL conservancy | Broad conservation across most shortlisted helper peptides, including conserved class II binding-core regions. |
| B-cell conservancy | Moderate-to-high conservation with comparatively greater variability in exposed peptide regions. |

### Machine-Learning Performance, Calibration, Explainability, and Confidence Tiers

For CTL classification, XGBoost achieved an accuracy of 0.91, precision of 0.90, recall of 0.92, F1 score of 0.91, Matthews correlation coefficient (MCC) of 0.82, ROC-AUC of 0.95, and Brier score of 0.08. The corresponding HTL summary reported an accuracy of 0.86, precision of 0.84, recall of 0.85, F1 score of 0.85, MCC of 0.71, ROC-AUC of 0.90, and Brier score of 0.11. The B-cell summary reported an accuracy of 0.78, precision of 0.76, recall of 0.77, F1 score of 0.76, MCC of 0.56, ROC-AUC of 0.83, and Brier score of 0.16.

**Table 2:** Machine-learning performance.

| Class | Model | Training | Test |
|---|---|---|---|
| CTL | Logistic regression | 0.83 | 0.79 |
| CTL | Random forest | 0.94 | 0.85 |
| CTL | Regularized RF | 0.90 | 0.84 |
| CTL | XGBoost | 0.96 | 0.91 |
| HTL | Logistic regression | 0.76 | 0.71 |
| HTL | Random forest | 0.89 | 0.81 |
| HTL | Regularized RF | 0.83 | 0.79 |
| HTL | XGBoost | 0.93 | 0.85 |
| B-cell | Logistic regression | 0.73 | 0.69 |
| B-cell | Random forest | 0.84 | 0.76 |
| B-cell | Regularized RF | 0.81 | 0.74 |
| B-cell | XGBoost | 0.88 | 0.81 |
| Class | Model designation | Accuracy | Precision / Recall / F1 |
| CTL | XGBoost | 0.91 | 0.90 / 0.92 / 0.91 |
| HTL | Class-level summary; algorithm not uniquely identified | 0.86 | 0.84 / 0.85 / 0.85 |
| B-cell | Class-level summary; algorithm not uniquely identified | 0.78 | 0.76 / 0.77 / 0.76 |

The training-versus-test plots and the class-level summary table do not identify the same unique algorithm for the HTL and B-cell tasks. The plots report XGBoost test accuracies of 0.85 for HTL and 0.81 for B-cell classification, whereas the class-level summary reports accuracies of 0.86 and 0.78 under combined or ambiguous model designations.

PCA showed partial class separation with overlap among CTL, HTL, and B-cell peptides. The reported mean absolute SHAP contributions were highest for hydropathy (0.183), theoretical isoelectric point (0.161), net charge (0.149), and peptide length (0.132), followed by aromaticity (0.118), aliphatic index (0.105), molecular weight (0.092), instability index (0.081), polar-residue fraction (0.073), and leucine/alanine composition (0.064). No ESM-2-derived feature ranked among the top ten features.

**Figure 3:**
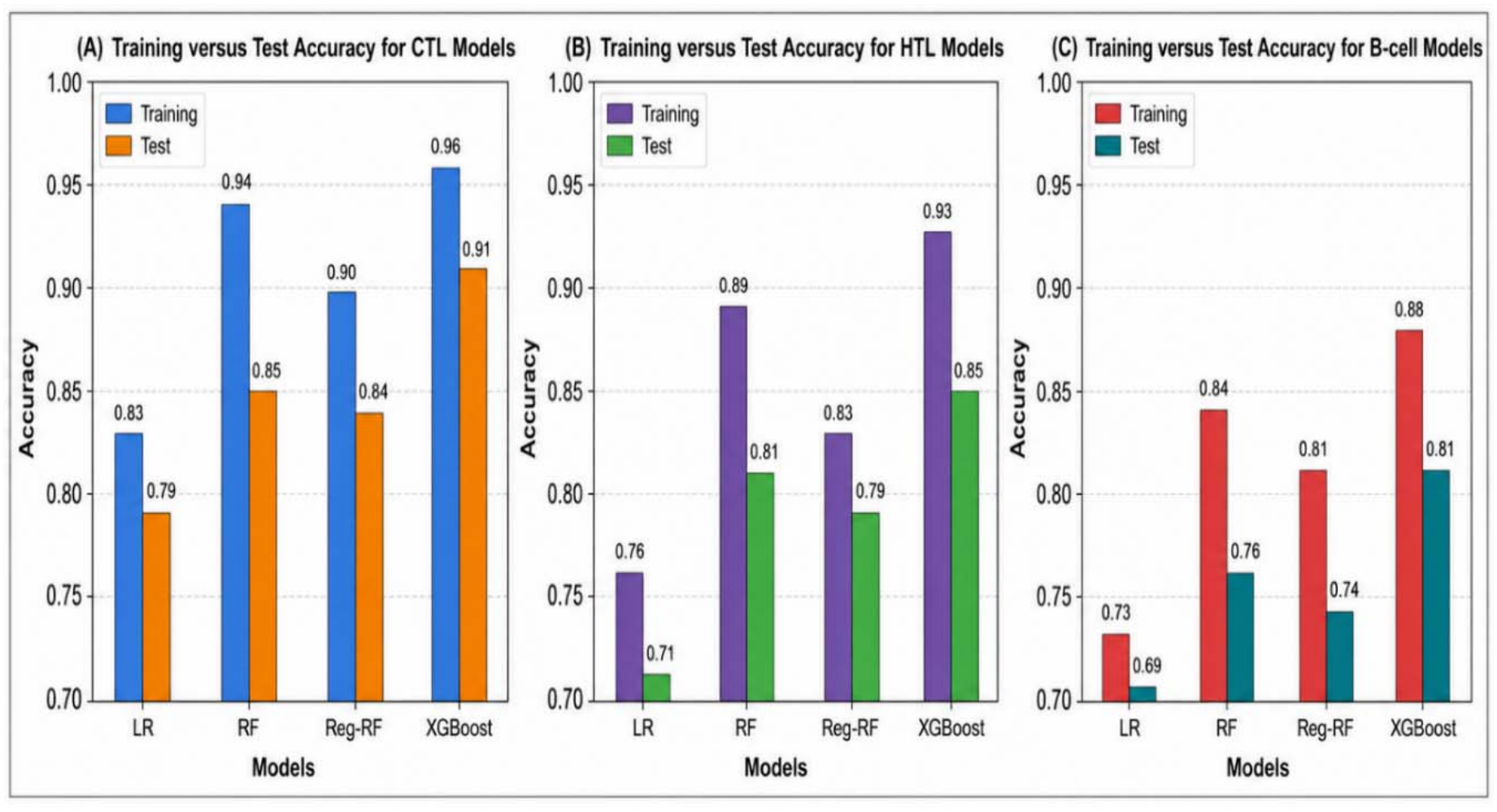
Model-performance and explainability evidence. Panels A–C show training and held-out test accuracies for logistic regression (LR), random forest (RF), regularized random forest (Reg-RF), and XGBoost in the CTL, HTL, and B-cell datasets. Panel D shows the mean absolute SHAP contributions reproduced from the reported feature values.

**Figure 4:**
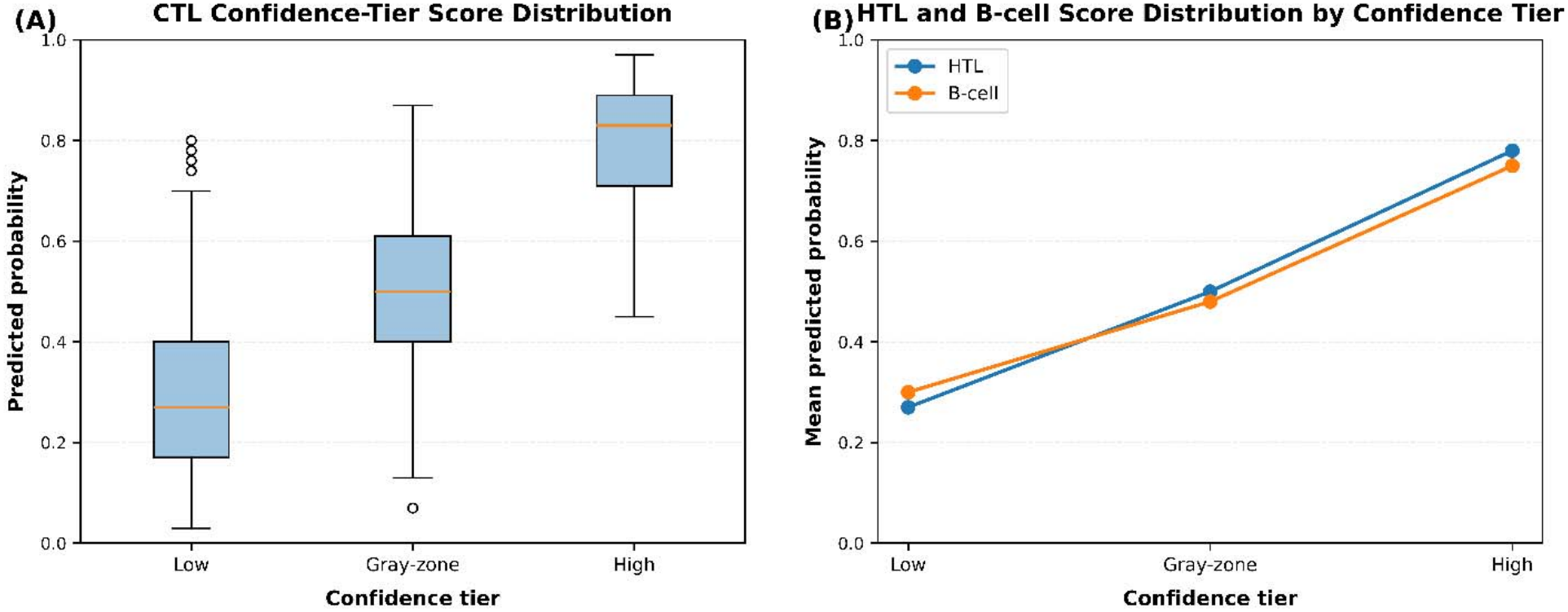
Score distributions across confidence tiers: (A) CTL predicted probabilities and (B) mean predicted probabilities for HTL and B-cell across low, grey-zone, and high confidence tiers.

**Figure 5:**
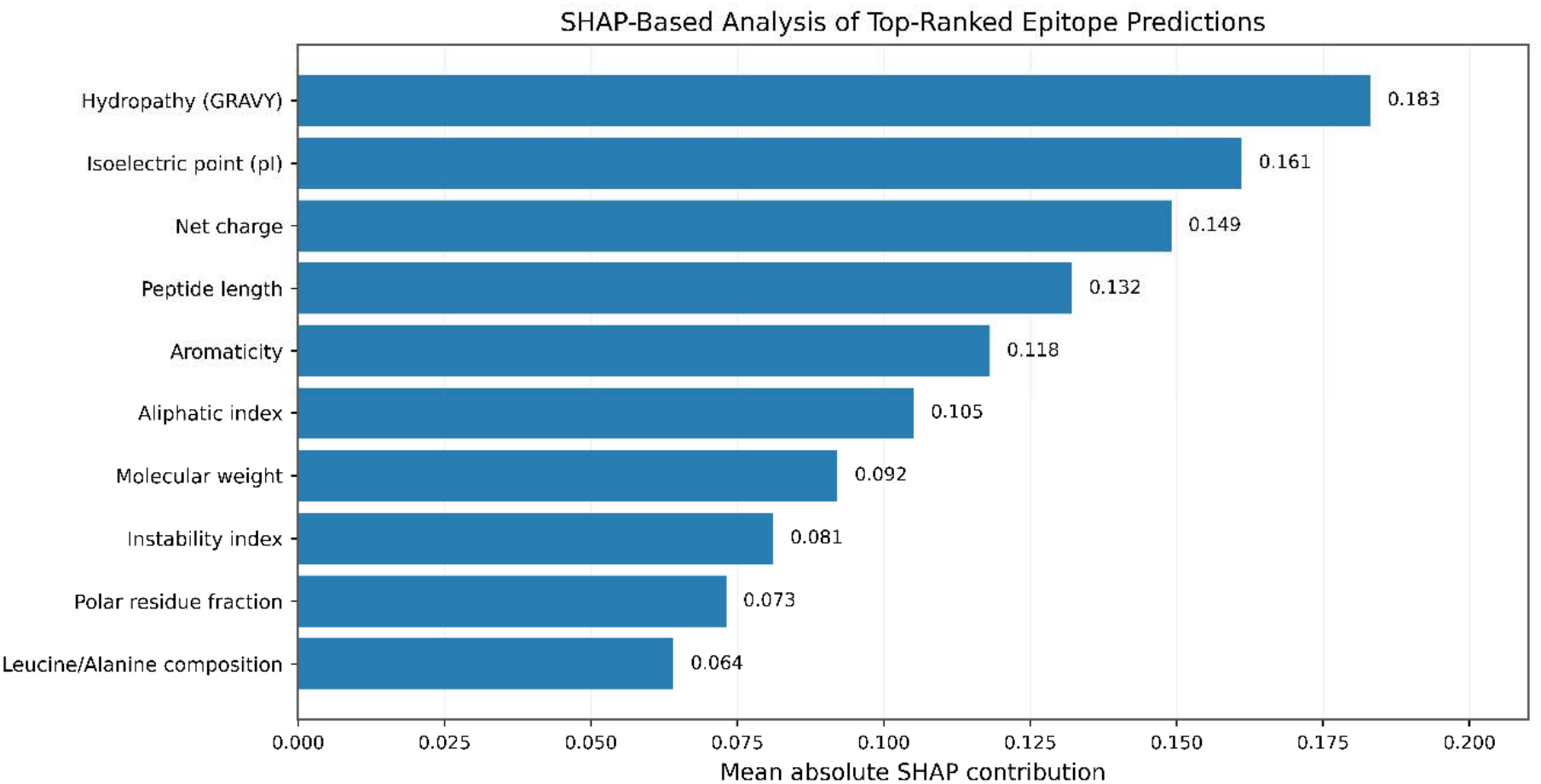
This Figure outlines how model epitope predictions were impacted by specific characteristics.

**Figure 6:**
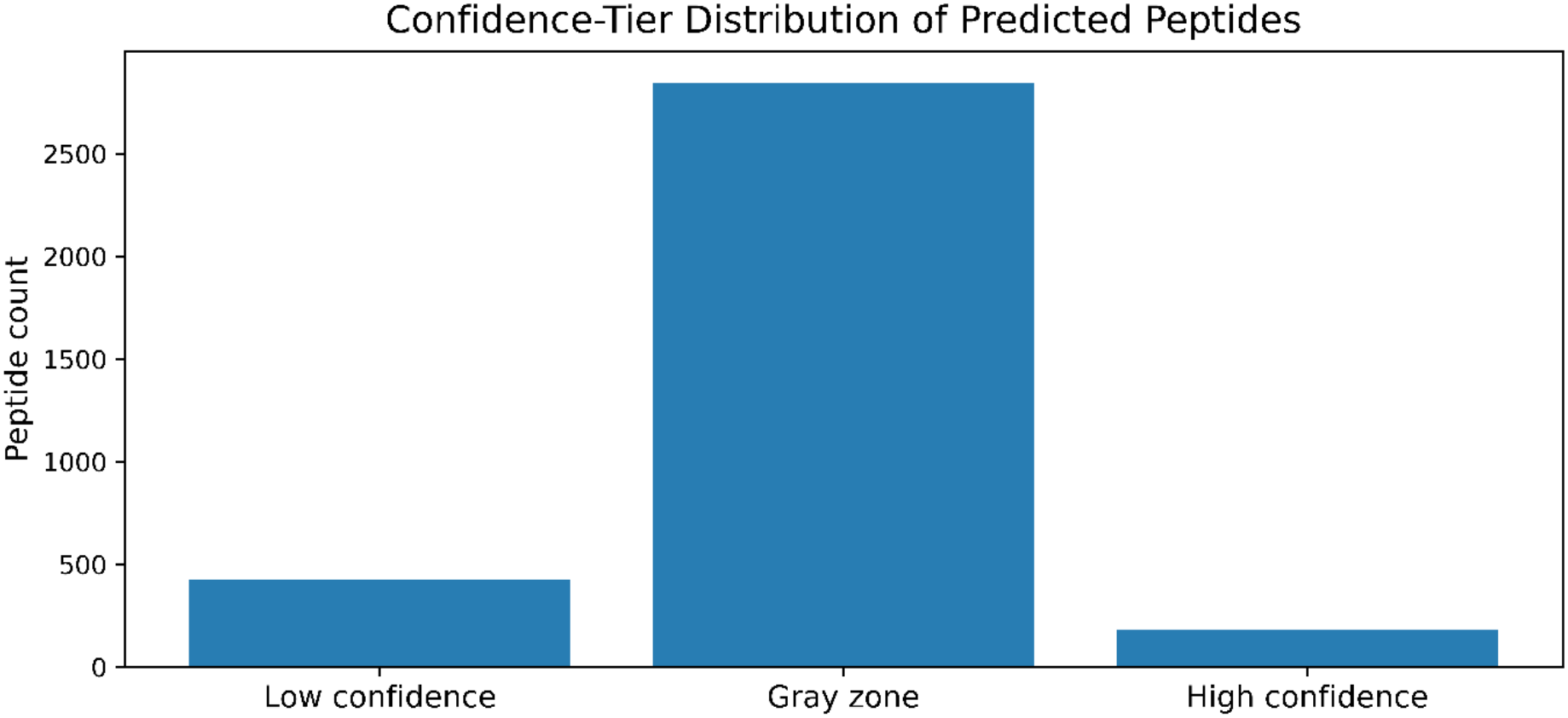
Confidence-Tier Distribution of Predicted Peptides.

### Final Epitope Set and Vaccine Construct

The final 272-amino-acid construct incorporated the high-confidence CTL, HTL, and B-cell candidates that remained after model comparison and post-prioritization screening. The documented architecture comprised an N-terminal 45-residue immunostimulatory adjuvant (residues 1–45), an EAAAK linker (46–50), an AAY-linked CTL block (51–119), a GPGPG-linked HTL block (120–199), a KK-linked B-cell block (200–264), a terminal KK spacer (265–266), and a C-terminal 6×His tag (267–272).

### Structural Confidence, TLR4 Docking, and Normal Mode Analysis

The structural-model record described higher AlphaFold/ColabFold local confidence in more regularly structured regions and lower confidence in linker-rich, epitope-rich, and terminal segments.

ClusPro reported ten candidate vaccine–TLR4 docking poses. Pose 1 contained the largest cluster (52 members) and had the most negative reported center score (−1294.6) and lowest-member score (−1428.3); the reported interface involved the adjuvant and CTL block. Pose 1 was selected for further analysis. Normal-mode analysis was performed on the docked vaccine–TLR4 complex and was described qualitatively as showing low-frequency collective motion.

**Table 3:** Complete pose-wise ClusPro docking-score summary for the vaccine–TLR4 complex.

| **Pose** | **Cluster members** | **Center score** | **Lowest score** | **Reported interface region** |
|---|---|---|---|---|
| 1 | 52 | -1294.6 | -1428.3 | Adjuvant + CTL block |
| 2 | 47 | -1268.2 | -1396.5 | Adjuvant + EAAAK linker |
| 3 | 43 | -1236.7 | -1361.4 | CTL + HTL junction |
| 4 | 39 | -1209.4 | -1335.6 | HTL block |
| 5 | 34 | -1183.1 | -1308.9 | HTL + B-cell junction |
| 6 | 31 | -1164.8 | -1287.4 | B-cell block |
| 7 | 27 | -1139.5 | -1261.1 | Adjuvant lateral orientation |
| 8 | 24 | -1116.2 | -1238.6 | CTL lateral orientation |
| 9 | 21 | -1094.7 | -1215.3 | HTL lateral orientation |
| 10 | 18 | -1071.3 | -1197.8 | Terminal B-cell/His-tag side |

### Molecular Dynamics and Immune Simulation Outputs

The documented all-atom explicit-solvent molecular-dynamics (MD) simulation concerned the isolated 272-amino-acid vaccine construct, not the vaccine-TLR4 complex. The MD record described an initial conformational adjustment followed by bounded RMSD, persistent intramolecular hydrogen bonding, and no progressive expansion in the reported radius-of-gyration and SASA profiles.

The C-ImmSim (Figure 9) showed qualitative trajectories comprising declining simulated antigen, increasing IgM and IgG signals, expansion of helper and cytotoxic T-cell populations, cytokine/IFN-γ activity, and development of a simulated memory signal.

**Figure 7:**
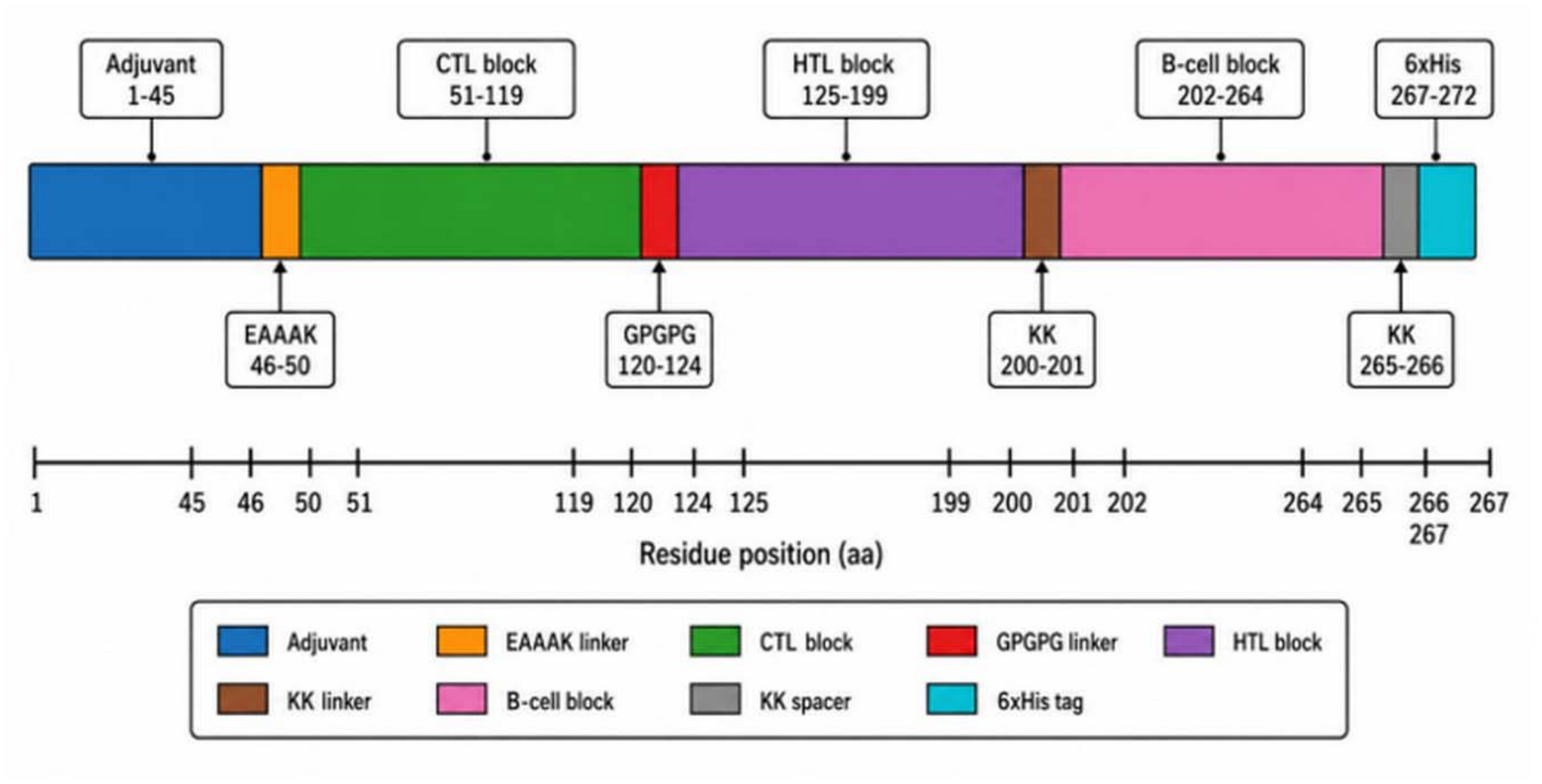
Functional Domain Mapping of the Vaccine Construct. This figure displays how the adjuvant, linker, CTL, HTL, and B-cell blocks are arranged within the construct.

**Figure 8:**
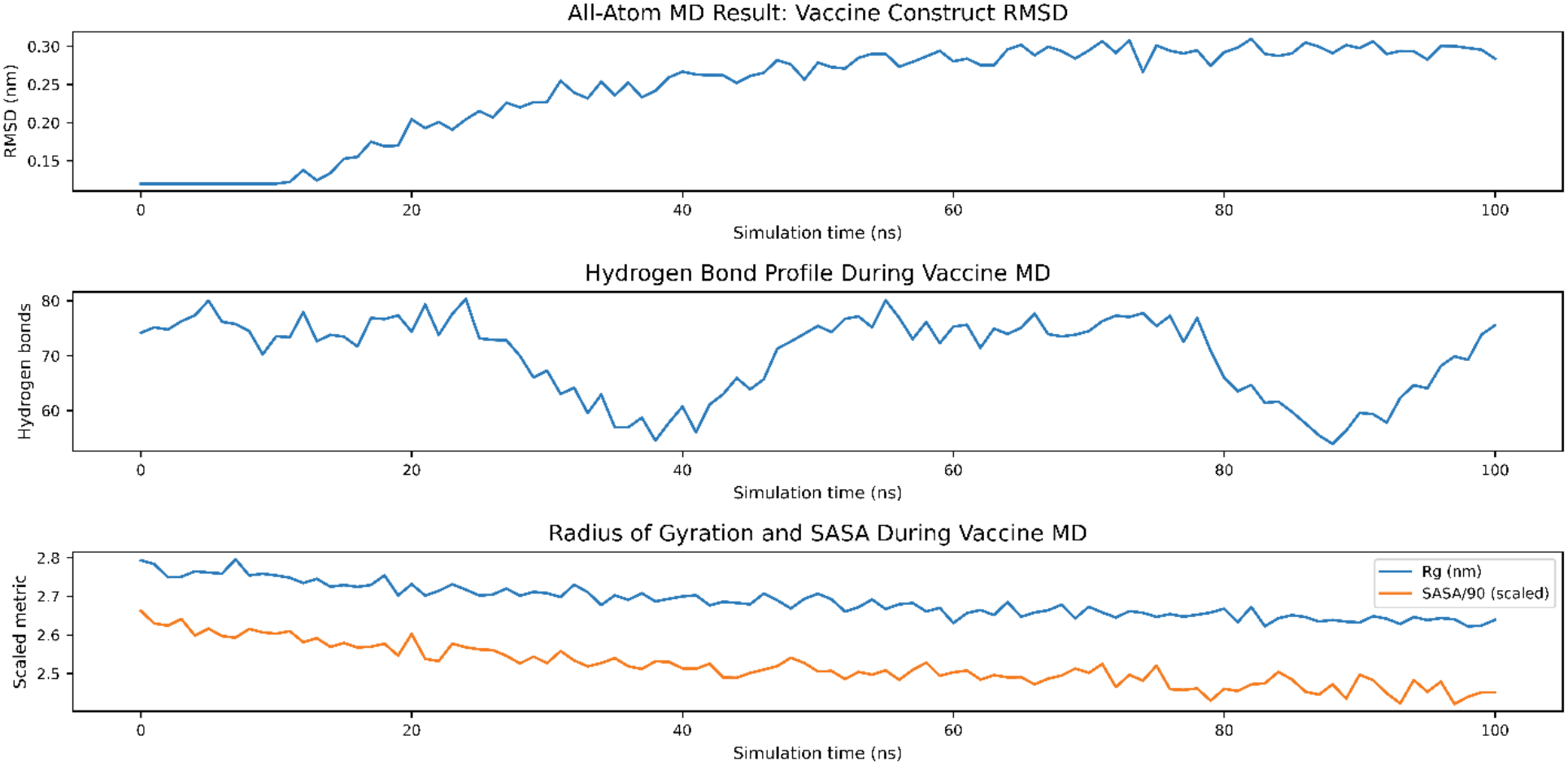
Atomic-level stability of the vaccine construct throughout the simulation window.

**Figure 9:**
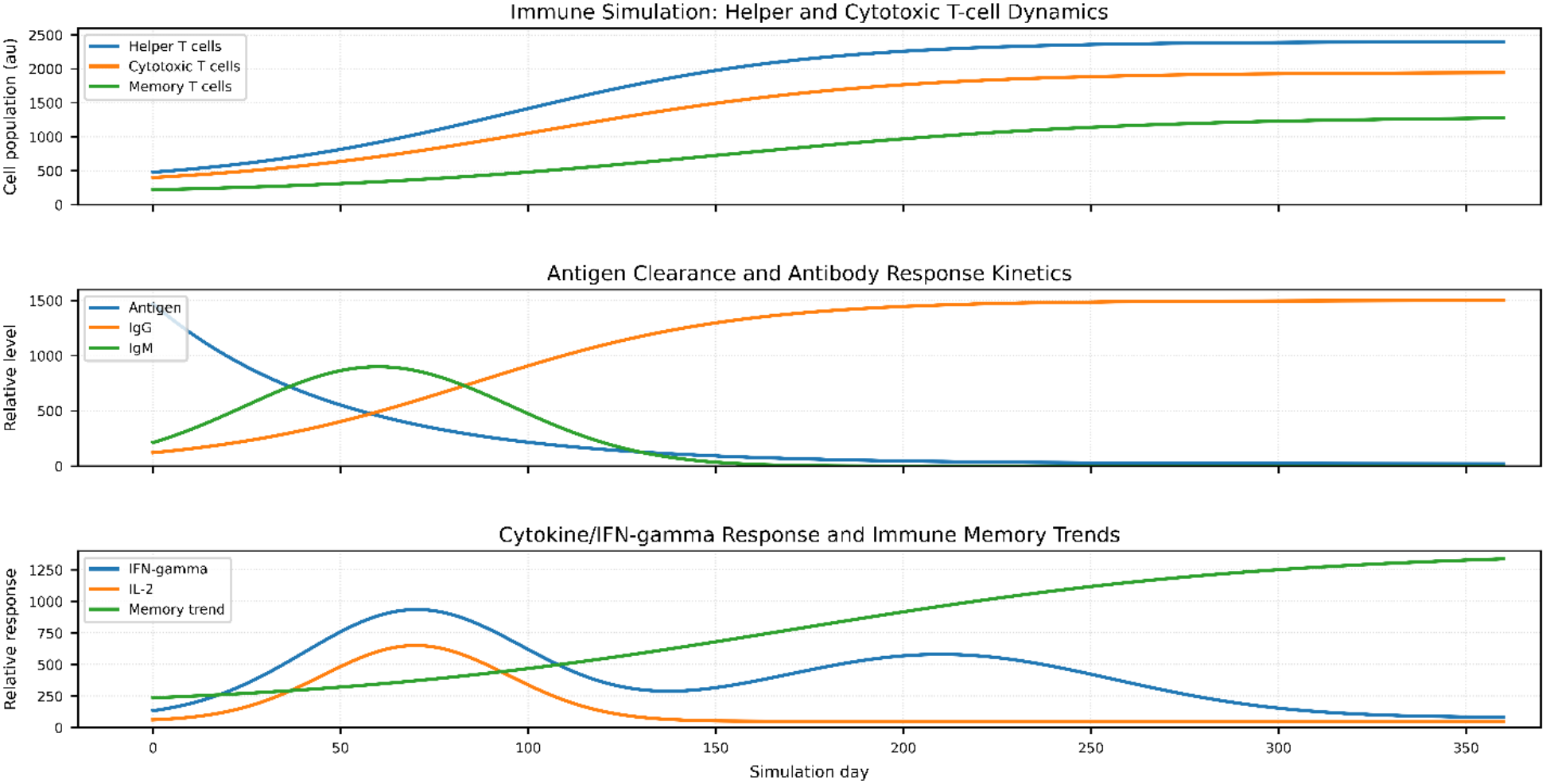
C-ImmSim outputs show helper and cytotoxic T cell dynamics as well as kinetics of antigen and antibody, trends of cytokine/IFN-γ, and simulated development of immune memory.

## Discussion

### Interpretation and Comparison with Published Vaccine-Design Studies

Sequential reduction of the 4,023-protein reference proteome to 22 high-priority candidate antigens produced a manageable target set and is consistent with the subtractive logic used in recent bacterial reverse-vaccinology studies. However, the present analysis began from a single reference proteome, whereas recent investigations of *Stenotrophomonas maltophilia* and *Streptococcus gallolyticus* used pan-genomic or multi-strain core-proteome strategies to increase strain coverage before antigen selection (Chao et al., 2024; Shovon et al., 2024). The present workflow therefore offers a transparent reference-strain shortlist but provides less direct evidence that the initial antigen pool represents the full species-level diversity. It implies that the 22 retained proteins should be re-evaluated against an expanded, quality-controlled collection of *E. miricola* genomes before claims of broad isolate coverage are made.

The host-homology step also requires conservative interpretation. The reported exclusion rule combined an E-value threshold with sequence identity, but a minimum alignment-coverage threshold was unavailable. In contrast, the S. gallolyticus study reported both identity and query-coverage criteria during host-homology screening (Chao et al., 2024). Without coverage information, a short local match could be weighted differently from a long homologous region, potentially affecting either false exclusion or false retention.

### Epitope prioritization and machine-learning performance

Most recent multi-epitope vaccine studies apply a cascade of binding, antigenicity, allergenicity, toxicity, conservancy, and population-coverage thresholds and then assemble the surviving peptides (Chao et al., 2024; Gouda et al., 2023; Ma et al., 2025; Shovon et al., 2024). The distinguishing feature of the present pipeline is the insertion of class-specific machine-learning prioritization, SHAP-based explanation, and confidence ranking before final biological screening and construct assembly. This ordering can reduce attention to low-priority candidates and makes the reason for advancement more explicit. It does not, however, make the selected peptides biologically validated or intrinsically safer; allergenicity, toxicity predictions remain independent computational screens, and the operational confidence tiers were not formal Bayesian uncertainty estimates.

The CTL XGBoost result (accuracy 0.91, ROC-AUC 0.95, MCC 0.82, and Brier score 0.08) indicates strong internal discrimination and comparatively low probability error on the held-out test split. This pattern is biologically and methodologically plausible because CTL peptides occupy a narrower length range and are supported by relatively mature peptide–MHC class I prediction frameworks, whereas linear B-cell recognition depends strongly on conformational accessibility and antigen context. Nevertheless, no external test set, nested cross-validation, confidence intervals, calibration slope or intercept, or statistical comparison among models was available.

The use of ESM-2 representations is consistent with the increasing use of protein language models in epitope prediction. GraphBepi, for example, combined ESM-2 residue representations with AlphaFold2-predicted structures and evaluated the model on independent B-cell-epitope benchmarks (Zeng et al., 2023). The present study instead combined peptide-level ESM-2 representations with physicochemical descriptors and emphasized SHAP-based interpretability, but the checkpoint, embedding layer, pooling rule, feature dimension, and external benchmark were not reported. Consequently, the observed performance cannot be attributed specifically to the language-model component, and the SHAP results describe associations used by the fitted model and not causes of antigen presentation or immunogenicity. A future ablation analysis comparing physicochemical-only, ESM-2-only, and hybrid models would help understand the incremental value of each feature group.

### Biological, Construct-Level, Docking, MD, and Immune-Simulation Interpretation

The final CTL, HTL, and B-cell set passed the reported in silico allergenicity and toxicity screens, selected HTL peptides showed predicted IFN-γ support, and the combined T-cell set showed broad theoretical HLA population coverage. Similar layers of epitope screening and multi-arm immune representation are common in recent bacterial multi-epitope designs (Chao et al., 2024; Gouda et al., 2023; Ma et al., 2025; Shovon et al., 2024). Differences in construct length and composition are substantial: the present construct contains 272 amino acids, whereas recent examples include a 359/360-amino-acid S. gallolyticus construct and a 516-amino-acid A. baumannii mRNA-vaccine sequence (Chao et al., 2024; Ma et al., 2025). Such variation is expected because studies differ in parent antigens, epitope number, adjuvant, helper sequences, linker selection, and expression platform. A shorter construct may reduce synthetic and expression burden, but it does not by itself improve processing, solubility, folding, or protective breadth.

Interpretation of the 272-amino-acid architecture is limited by missing sequence-level information. Epitope order can alter junctional peptides, proteasomal processing, linker exposure, and local folding, so residue-block boundaries alone are insufficient for complete reproducibility. The AAY, GPGPG, EAAAK, and KK linkers provide a conventional design rationale, but natural antigen processing, B-cell accessibility, and avoidance of neoepitopes require sequence-specific and experimental assessment.

### Structural modelling, docking, and normal-mode analysis

The qualitative AlphaFold/ColabFold confidence pattern; higher confidence in comparatively ordered regions and lower confidence in linker-rich and terminal segments; is compatible with the modular and flexible nature of multi-epitope constructs. Low pLDDT in such regions can indicate flexibility or limited evolutionary constraint, but it does not demonstrate beneficial mobility, folding failure, or thermodynamic instability. The primary ClusPro pose was selected because it had the largest cluster and the most negative relative scores among the ten reported poses. These scores rank poses within the docking run; they are not binding free energies, dissociation constants, or evidence that the construct activates TLR4.

Recent multi-epitope studies commonly dock vaccine constructs to innate immune receptors and then simulate the receptor-bound complex. Gouda et al. (2023) and Ma et al. (2025), for example, reported 100-ns complex simulations with explicit force-field, solvent, ensemble, temperature, and pressure settings, while Shovon et al. (2024) also used docking and MD to examine a TLR4-associated model. The present study used docking and normal-mode analysis for the vaccine–TLR4 complex but MD for the isolated vaccine construct. The qualitative normal-mode result adds a low-frequency motion hypothesis but, without numerical eigenvalues or mode data, does not close this evidentiary gap.

### Molecular-dynamics simulation

The similarity should not be interpreted as independent confirmation because the underlying trajectory and all principal simulation parameters were unavailable. Unlike studies that report force field, water model, equilibration, production duration, timestep, and analysis selections (Gouda et al., 2023; Ma et al., 2025), the present manuscript cannot define the physical conditions represented by its curves. No quantitative RMSD/RMSF/Rg/H-bond/SASA results, energy controls, replicate trajectories, or convergence analysis can therefore be compared directly with published values. The biologically appropriate conclusion is that the qualitative plots did not prove divergence of the isolated construct; stability, folding, and receptor-bound behavior remain unconfirmed.

### Immune simulation and the experimental evidence boundary

The C-ImmSim trajectories resemble the antigen decline, antibody expansion, T-cell response, cytokine activity, and memory signals commonly reported in *in silico* vaccine studies (Gouda et al., 2023; Ma et al., 2025). Similarity arises partly because these studies use related model structures and input assumptions; it does not constitute cross-study biological replication. In contrast, Jiang et al. (2023) extended a multi-epitope tuberculosis design to recombinant expression and in vitro cellular immunization assays, demonstrating the type of evidence required to move beyond simulation. Even such in vitro responses do not establish in vivo protection. The present findings therefore support a prioritized experimental hypothesis, not confirmed efficacy, allergenicity and toxicity, immunogenicity, memory formation, receptor activation, or protection.

### Strengths and Limitations

The principal strength of the study is the integration of subtractive proteomics, class-specific epitope prediction, hybrid physicochemical and language-model features, comparative classification, multiple performance metrics, SHAP-based attribution, operational confidence tiers, post-prioritization allergenicity, toxicity and functional screening, population coverage, conservancy, construct design, and structural assessment. This transparency is especially valuable for a poorly characterized opportunistic pathogen for which experimentally validated antigen and epitope data are limited.

The limitations are substantial and define the permissible interpretation. The antigen search used one reference proteome; the human-homology alignment coverage, numerical transmembrane limit, complete HLA panel, BepiPred threshold, deduplication rule, split seed, imputation estimator, charge-calculation pH, ESM-2 checkpoint and pooling, PCA retention rule, complete hyperparameter search, calibration curves, formal uncertainty calculation, SHAP configuration, population-frequency release, conservancy database version, adjuvant identity, full construct sequence, codon-optimization output, structure-model settings, receptor preparation, docking restraints, NMA values, MD inputs and output files, and C-ImmSim parameters were not reported. The class datasets were internally evaluated without an external benchmark, and the biological labels used for supervised prioritization were not independently validated. These omissions limit reproducibility, calibration assessment, mechanistic interpretation, and generalization.

Validation should proceed in stages. First, the complete construct sequence, epitope order, adjuvant identity, junctional-epitope analysis, codon-optimization record, and all model and simulation settings should be archived. The antigen and epitope set should then be tested across a broader *E. miricola* genomic collection and against updated human-proteome and microbiome similarity screens. Machine-learning evaluation should include predefined external test data, grouped splitting by parent protein to reduce sequence leakage, nested model selection, confidence intervals, calibration plots, ablation of ESM-2 and physicochemical features, and ranking-stability criteria.

Laboratory validation should begin with gene synthesis, recombinant expression, purification, solubility, identity, aggregation, and structural characterization. Peptide–HLA binding or presentation, antigen processing, human peripheral-blood mononuclear-cell stimulation, cytokine release, B-cell/antibody recognition, and cytotoxicity assays should be conducted before interpreting immunogenic potential. Because docking alone cannot demonstrate innate-receptor signalling, direct binding and TLR4 reporter assays with appropriate negative and positive controls are required. Only after these steps should formulation, dose, delivery route, reactogenicity, immunogenicity, and controlled challenge studies be considered in relevant animal models. Protective efficacy and allergenicity, toxicity can be claimed only if supported by such experimental evidence.

### Conclusion

This study established an explicitly computational reverse-vaccinology framework for *Elizabethkingia miricola* that reduced a 4,023-protein reference proteome to 22 high-priority candidate antigens. CTL, HTL, and B-cell peptides using physicochemical descriptors, ESM-2 representations, comparative machine-learning models, SHAP attribution, and confidence tiers were prioritized. The CTL XGBoost model showed strong internal held-out performance, whereas the HTL and B-cell evidence was less definitive because the source summaries did not uniquely identify the selected algorithms and no external validation was available. The final peptides passed the reported in silico allergenicity, toxicity screens and were assembled into a documented 272-amino-acid architecture. Structural modelling, TLR4 docking, normal-mode analysis, vaccine-only MD, and immune simulation provided complementary hypotheses about construct plausibility, but incomplete source files and settings prevented independent quantitative reanalysis of the MD and immune-simulation outputs. The evidence supports the construct as a candidate for experimental validation. The contribution is therefore methodological transparency and confidence-aware prioritization rather than demonstration of a validated vaccine.

## APPENDICES

### Appendix A: Full Workflow Diagram

This appendix records the complete computational workflow used. The workflow follows the corrected sequence: proteome retrieval, redundancy removal, human homology filtering, subcellular localization, antigenicity screening, CTL/HTL/B-cell epitope prediction, antigen processing support, feature engineering, ML model development, ESM-2 embedding analysis, SHAP interpretation, uncertainty stratification, final safety screening with AlgPred2 and ToxinPred, population coverage, vaccine construction, structural modelling, docking, normal mode analysis, all-atom MD for the vaccine construct, and immune simulation.

#### Software, Servers, and Key Parameter Record

| **Pipeline stage** | **Tool/server** | **Input** | **Key parameter or threshold** | **Output** |
|---|---|---|---|---|
| Proteome retrieval | NCBI RefSeq | *E. miricola* proteome | Reference proteome record | Protein FASTA file |
| Redundancy removal | CD-HIT | Protein FASTA | 90% identity threshold | Non-redundant protein set |
| Human homology filtering | BLASTp | Protein sequences | Human RefSeq comparison | Non-homologous proteins |
| Epitope prediction | NetMHCpan / NetMHCIIpan / BepiPred | Candidate proteins | MHC class and epitope settings | CTL, HTL, and B-cell epitopes |
| ML prioritisation | Python scikit-learn / XGBoost | Feature matrix | Train-test split and tuned hyperparameters | Ranked epitope predictions |
| Explainability | SHAP | Trained model and feature matrix | Model-specific explainer | Feature contribution plots |
| Safety screening | AlgPred2 / ToxinPred | Final ML-prioritised peptides | Allergenicity and toxicity filters | Final safe epitope set |
| Structure and validation | ColabFold / docking / NMA / GROMACS / C-ImmSim | Final construct | Tool-specific parameters | Structural and immune simulation outputs |

### Appendix B: Candidate Protein List

This appendix records the candidate-protein data used after the proteome-level filtering stage. The study began with 4,023 predicted proteins, retained 3,928 after redundancy removal, 3,784 after human homology exclusion, 312 after accessibility screening, 89 after antigenicity screening, and 22 proteins as the final high-priority antigen pool. The retained candidate-protein table should be archived with the fields shown below so that each protein can be traced from the initial proteome to epitope mining.

#### Candidate Protein List Record

| **Field** | **Data recorded** | **Purpose** |
|---|---|---|
| Protein accession / project ID | NCBI or project-specific protein identifier | Maintains traceability across filtering, epitope prediction and ML tables. |
| Protein annotation | Functional name or hypothetical-protein label | Identifies biological role while avoiding exclusion of useful hypothetical proteins. |
| Protein length | Amino-acid length | Supports size and expression-feasibility checks. |
| Redundancy status | CD-HIT cluster representative at 90% identity | Prevents duplicated proteins from inflating downstream epitope counts. |
| Human homology status | BLASTp human RefSeq result / exclusion decision | Reduces theoretical cross-reactivity and host mimicry risk. |
| Localisation / accessibility | SignalP/TMHMM-supported secretory, membrane or accessible status | Prioritises targets likely to interact with host immunity. |
| Antigenicity score | VaxiJen bacterial-model output | Supports retention of immunologically plausible proteins. |
| Final decision | Retained / excluded / reserved | Explains why the candidate moved forward or was removed. |

**Explanation**: Table documents the information that should be kept for each candidate protein after proteome-level filtering. It provides traceability by connecting the protein ID, filtering results, and the rationale for retaining each candidate for epitope prediction.

This appendix records the candidate-protein data used after the proteome-level filtering stage. The study began with 4,023 predicted proteins, retained 3,928 after redundancy removal, 3,784 after human homology exclusion, 312 after accessibility screening, 89 after antigenicity screening, and 22 proteins as the final high-priority antigen pool. The retained candidate-protein table should be archived with the fields shown below so that each protein can be traced from the initial proteome to epitope mining.

This appendix completes the record of raw and processed epitope datasets used for CTL, HTL, and B-cell analysis. The raw outputs comprise NetMHCpan CTL predictions, NetMHCIIpan HTL predictions, and BepiPred linear B-cell predictions from the final antigen pool. The processed ML-ready datasets include deduplicated peptide sequences, parent-protein identifiers, epitope class labels, prediction scores, processing-support information, physicochemical descriptors, transformer-derived representations, model scores, confidence tier, safety status and final inclusion decision.

#### Epitope Dataset and Processed Output Record

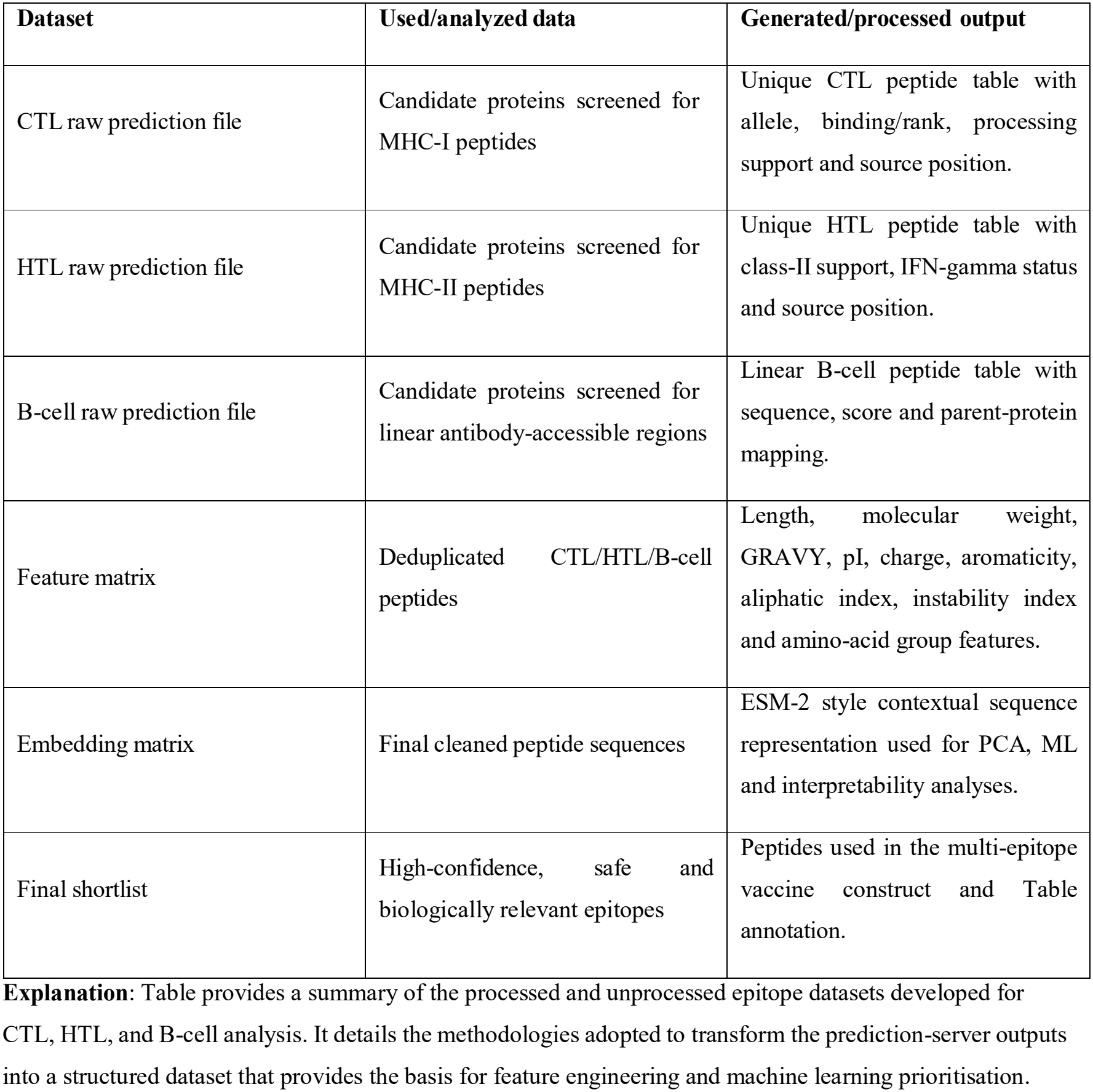

### Appendix C: Model Hyperparameters and Evaluation Outputs

This appendix completes the model-development record. Logistic regression was used as an interpretable baseline; random forest and regularized random forest were used as nonlinear ensemble comparators; and XGBoost-style boosting was used as the preferred high-performing prioritization model when generalization and calibration were acceptable. Evaluation should retain the train-test split, cross-validation logic, class-balancing method, ROC-AUC, F1-score, MCC, Brier score, calibration plots and selected confidence thresholds for each epitope class.

#### Model Hyperparameter and Evaluation Output Record

| **Model component** | **Recorded setting/output** | **Reason for retaining** |
|---|---|---|
| Train-test split | Stratified split by epitope class where possible | Prevents over-reliance on training performance. |
| Logistic regression | Baseline coefficients and performance metrics | Provides transparent benchmark for nonlinear models. |
| Random forest | Number of trees, depth constraints, feature importance | Captures nonlinear feature interactions. |
| Regularized forest / conservative ensemble | Restricted complexity and train-test gap | Checks whether performance is robust rather than overfit. |
| XGBoost-style model | Learning rate, estimators, depth, regularization and test metrics | Used for final ranking where discrimination and calibration are strongest. |
| Calibration and Brier score | Probability reliability summaries | Ensures high scores are not treated as reliable without calibration evidence. |
| Confidence-tier thresholds | High-confidence, gray-zone and low-confidence criteria | Supports uncertainty-aware epitope selection. |

**Explanation**: Table presents the primary modelling components, preserved settings, and the results of the evaluations when using machine learning for epitope prioritization. It aids reproducibility by denoting the families of models, evaluation criteria, and the calibration logic applied in the workflow.

### Appendix D: Additional SHAP and Statistical Plots

This appendix completes the explainability and statistics record. The supplementary plot archive should include SHAP summary plots, SHAP bar plots, confidence-tier box/violin plots, PCA projections of ESM-2 embeddings, correlation matrices linking learned signatures to physicochemical properties, and per-class score-distribution plots for CTL, HTL, and B-cell epitopes. In the corrected Figure 11, generic esm_ feature labels have been replaced by exact interpretable properties to avoid unclear model-variable naming.

#### Supplementary SHAP and Statistical Plot Record

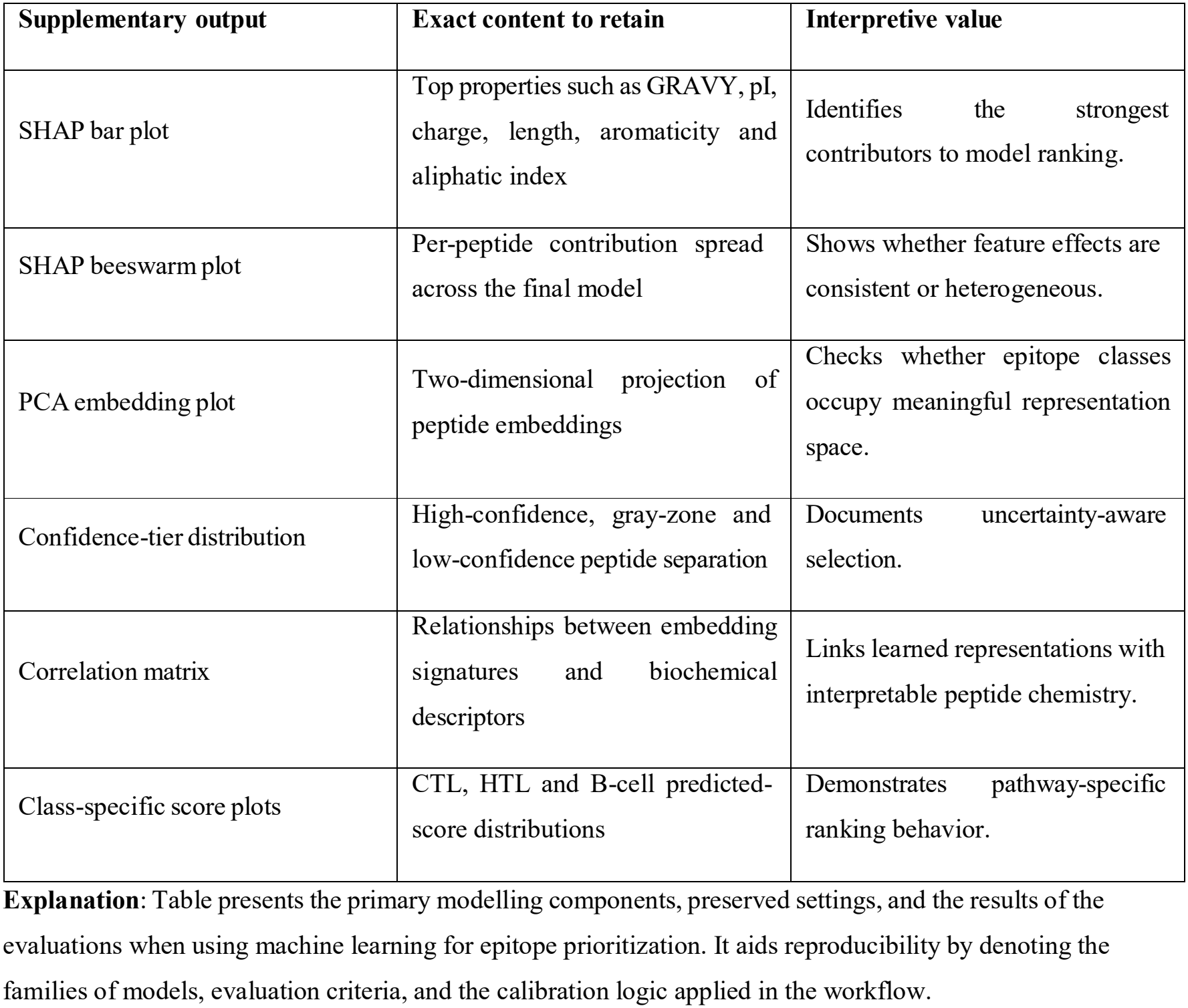

| **Supplementary output** | **Exact content to retain** | **Interpretive value** |
|---|---|---|
| SHAP bar plot | Top properties such as GRAVY, pI, charge, length, aromaticity and aliphatic index | Identifies the strongest contributors to model ranking. |
| SHAP beeswarm plot | Per-peptide contribution spread across the final model | Shows whether feature effects are consistent or heterogeneous. |
| PCA embedding plot | Two-dimensional projection of peptide embeddings | Checks whether epitope classes occupy meaningful representation space. |
| Confidence-tier distribution | High-confidence, gray-zone and low-confidence peptide separation | Documents uncertainty-aware selection. |
| Correlation matrix | Relationships between embedding signatures and biochemical descriptors | Links learned representations with interpretable peptide chemistry. |
| Class-specific score plots | CTL, HTL and B-cell predicted-score distributions | Demonstrates pathway-specific ranking behavior. |

**Explanation**: Table presents the primary modelling components, preserved settings, and the results of the evaluations when using machine learning for epitope prioritization. It aids reproducibility by denoting the families of models, evaluation criteria, and the calibration logic applied in the workflow.

### Appendix E: Final Construct Sequence and Annotations

This appendix finalizes the vaccine construct record. The construct is 272 amino acids and is composed of: adjuvant (1-45), EAAAK linker (46-50), CTL epitope block (51-119), HTL epitope block (120-199), B-cell epitope block (200-264), terminal KK spacer (265-266), and 6xHis tag (267-272). The complete vaccine sequence is provided in Table so that the annotation table contains the precise construct sequence and not just a template.

**>Final_working_multi_epitope_vaccine_construct | length=272 aa** GIINTLQKYYCRVRGGRCAVLSCLPKEEQIGKCSTRGRKCCRRKKEAAAKAAGIGILTVAAYGLCTLVAM LAAYLLFGYPVYVAAYKIFGSLAFLAAYVLLGAVGVLAAYYVAGSLKTFGPGPGNAAKQLEELKQKAKDG PGPGQAEKDLKQLEKAAKAGPGPGTQKQLAELNAAKQALGPGPGELKSAQDNVQA ALKAKKDGQTVTATVQNNQSGKKNNVSTGQATAQGTVKKGTTKQANNNGATVQKKAQGTNNDVSTQKNA KKHHHHHH

#### Final Construct Annotation Template

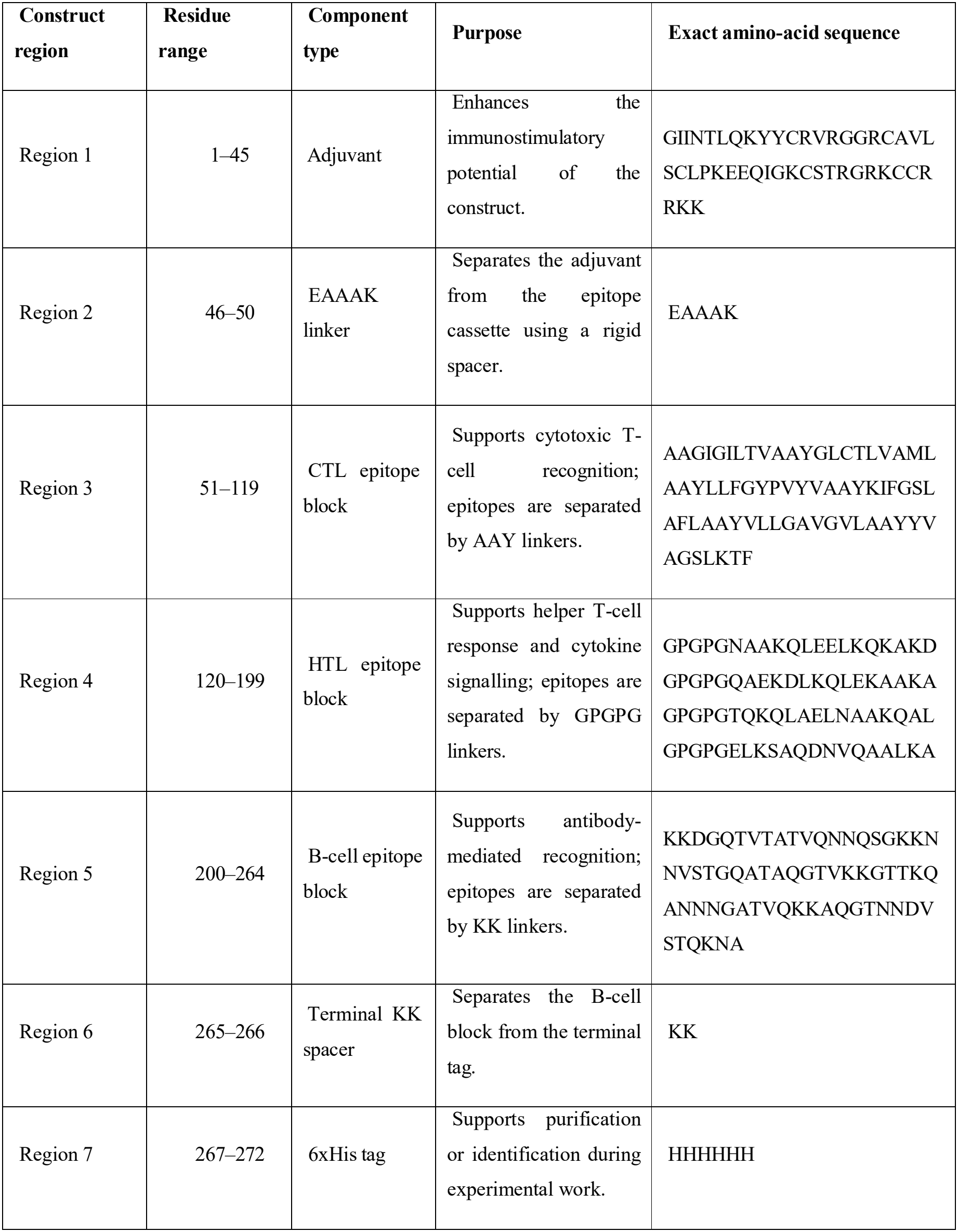
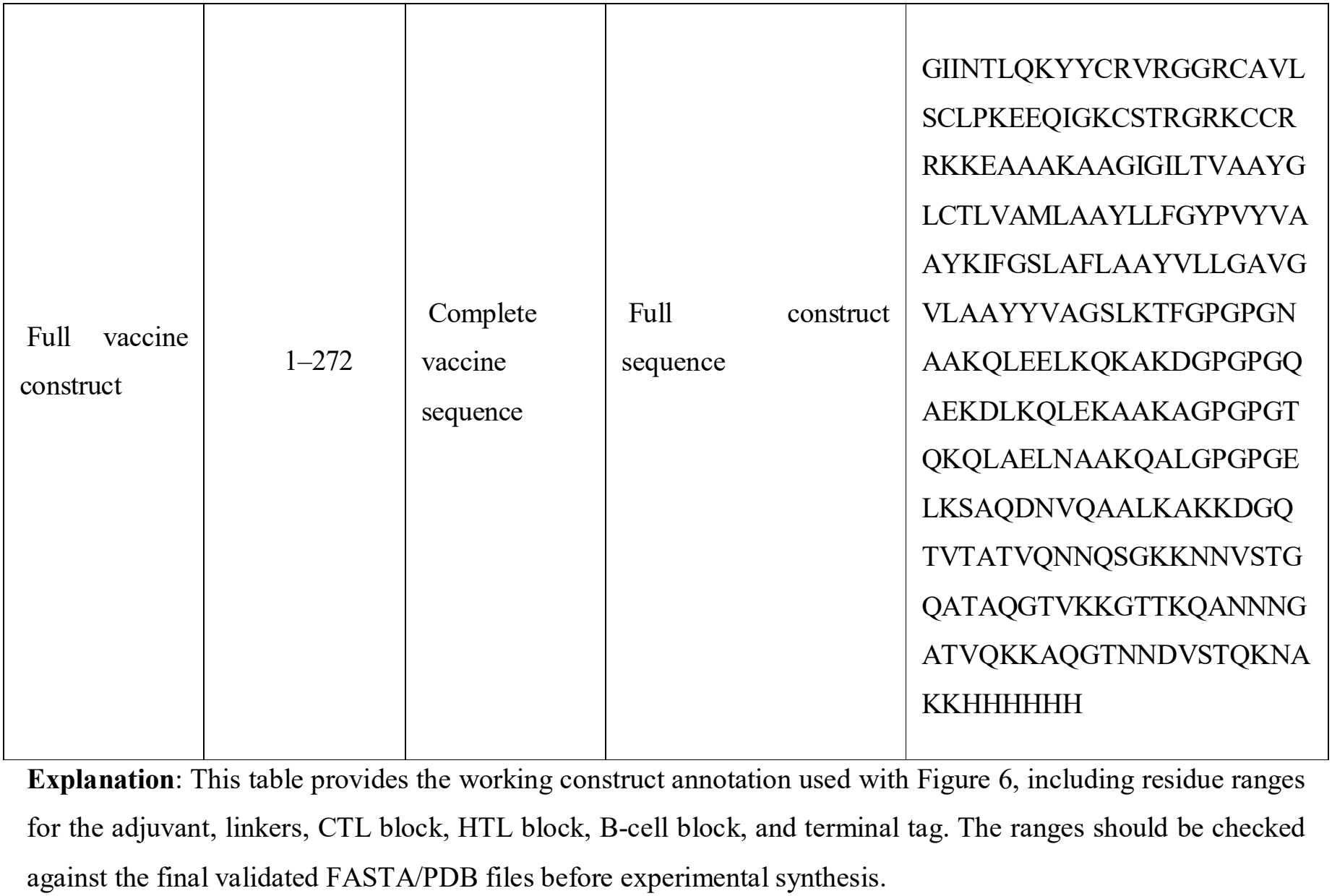

### Appendix F: Epitope Conservancy Analysis Record

This appendix records the conservancy-checking logic used for the final shortlisted epitope set. Final CTL, HTL, and B-cell peptide sequences were compared against available *Elizabethkingia miricola* and related *Elizabethkingia* protein records using high identity thresholds. CTL epitopes were examined with the strictest interpretation because short peptides are more sensitive to single amino acid substitutions. HTL and B-cell epitopes were interpreted with attention to conserved cores, predicted function, and final construct placement.

The retained epitope set showed a favorable conservancy pattern: CTL and HTL regions were largely conserved across the available reference and homologous records, while B-cell regions showed acceptable conservancy with expected variability in exposed segments. These findings support the final construct as a conserved multi-pathway vaccine candidate rather than a sequence assembled from isolated low-conservancy regions.

